# Cyclic electron transport via NADH dehydrogenase-like complex supports photosynthetic acclimation and plant growth under natural light dynamics in Arabidopsis

**DOI:** 10.64898/2026.11.26.769350

**Authors:** Hiromasa Kodama, Wataru Yamori

## Abstract

Cyclic electron transport (CET) around photosystem I (PSI) contributes to photosynthetic regulation and photoprotection. However, the physiological importance of NADH dehydrogenase-like (NDH)-dependent CET in *Arabidopsis thaliana* has generally been considered limited because NDH-deficient mutants exhibit relatively mild growth phenotypes. Here, we investigated two independent NDH-deficient Arabidopsis mutants, *crr2* and *crr4*, grown under three light regimes with the same daily light integral: steady light with a single prolonged high-light period, artificial fluctuating light, and natural-light-mimicking fluctuating light (outdoor light). NDH deficiency had little effect on plant growth under steady light but significantly reduced biomass accumulation under both fluctuating-light regimes. The effects of NDH deficiency on CO₂ assimilation were restricted to low irradiance in steady-light-grown plants but extended across a broader range of irradiances in plants grown under fluctuating or outdoor light. These effects were accompanied by alterations in photosynthetic electron transport and proton motive force regulation. During prolonged fluctuating-light exposure, NDH deficiency impaired photosynthetic electron transport, particularly in outdoor-light-grown plants, and increased susceptibility to PSI photoinhibition irrespective of the growth light regime. Furthermore, artificial and natural-light-mimicking fluctuations induced distinct photosynthetic acclimation responses, and several acclimatory adjustments observed in wild-type plants grown under outdoor light were not detected in the mutants. Our findings reveal a greater physiological importance of NDH-dependent CET in Arabidopsis than previously recognized and highlight the importance of the temporal pattern of irradiance during plant growth in determining the contribution of photosynthetic regulatory mechanisms to plant productivity.

**Significance statement:** Cyclic electron transport via the chloroplast NDH complex, previously considered to play a minor physiological role in Arabidopsis, is shown here to sustain photosynthetic performance and plant growth under dynamic light fluctuation environments. Our findings demonstrate that the physiological importance of photosynthetic regulatory mechanisms depends strongly on the light environment during plant growth.

## Introduction

In natural environments, plants experience substantial fluctuations in irradiance caused by cloud movement, changes in solar angle, and shading by surrounding leaves. These fluctuations challenge photosynthetic regulation because the activation of the Calvin–Benson cycle, the induction and relaxation of non-photochemical quenching (NPQ), and stomatal movements respond to changes in irradiance on different time scales (Pearcy, 1990; Yamori, 2016; Kaiser et al., 2018). Following a sudden increase in irradiance, photosynthetic electron transport can exceed the capacity of downstream metabolic reactions to utilize ATP and NADPH, increasing the risk of photosystem I (PSI) acceptor-side over-reduction and photoinhibition (Sonoike, 2011; Kono and Terashima, 2014). Conversely, following a decrease in irradiance, the slow relaxation of photoprotective mechanisms can limit photosynthetic efficiency and carbon gain (Armbruster et al., 2014; Kromdijk et al., 2016). Recent studies have demonstrated that improving stomatal opening and Rubisco activation enhances photosynthetic performance and plant growth under fluctuating light (Kimura et al., 2020; Yamori et al., 2026). Furthermore, chemical compounds with electron-accepting properties have been shown to improve photosynthetic performance and plant growth under light stress (Qu et al., 2025). Maintaining an appropriate balance between efficient carbon assimilation and photoprotection is therefore essential for sustaining photosynthesis and plant growth under dynamic light environments (Yamori and Shikanai, 2016).

Importantly, although the need to study plant physiological responses under field-relevant environmental conditions has been recognized (Annunziata et al., 2017; Morales and Kaiser, 2020), many mechanistic studies, particularly those using mutants of the model plant *Arabidopsis thaliana* (L.) Heynh., rely on plants grown under constant, relatively low irradiance in growth chambers and subsequently expose them to simulated light fluctuations, often in the form of square-wave light regimes, during photosynthetic measurements. Such experimental approaches may overlook the influence of the growth light environment on the acclimation of the photosynthetic apparatus. Previous studies have demonstrated that the temporal characteristics of irradiance during growth influence leaf development, photosynthetic capacity, NPQ properties, and stomatal behavior (Yin and Johnson, 2000; Alter et al., 2012; Vialet-Chabrand et al., 2017; Matthews et al., 2018). In particular, Arabidopsis plants grown under natural light differ from those grown under conventional growth chamber conditions in the composition and regulation of their photosynthetic apparatus (Mishra et al., 2012; Schumann et al., 2017). Furthermore, simplified artificial light fluctuations do not necessarily reproduce the photosynthetic acclimation responses induced by natural light dynamics (Vialet-Chabrand et al., 2017; Morales and Kaiser, 2020). These findings highlight the importance of considering the growth light environment when evaluating the physiological significance of photosynthetic regulatory mechanisms.

Cyclic electron transport (CET) around PSI plays an important role in regulating photosynthetic electron transport and balancing energy production and utilization. CET returns electrons from reduced ferredoxin to the plastoquinone pool, contributing to the formation of proton motive force (pmf) across the thylakoid membrane without net NADPH production. The resulting lumen acidification promotes energy-dependent non-photochemical quenching (qE) and photosynthetic control at the cytochrome *b₆f* complex, thereby regulating electron delivery to PSI and contributing to photoprotection (Munekage et al., 2004; Yamori and Shikanai, 2016; Degen and Johnson, 2024). In angiosperms, CET involves two major pathways: the antimycin A-sensitive pathway associated with PROTON GRADIENT REGULATION 5 (PGR5) and PGR5-LIKE PHOTOSYNTHETIC PHENOTYPE 1 (PGRL1), and the pathway mediated by the chloroplast NADH dehydrogenase-like (NDH) complex. The NDH complex forms a supercomplex with PSI and catalyzes electron transfer from reduced ferredoxin to plastoquinone, coupled with proton translocation across the thylakoid membrane (Peng et al., 2009; Strand et al., 2017). Because NDH directly pumps protons in addition to the proton translocation associated with electron transport through the cytochrome *b₆f* complex, NDH-dependent CET is expected to translocate more protons per electron cycled than the PGR5-associated pathway (Strand et al., 2017). Although both pathways contribute to photosynthetic regulation, their relative physiological importance varies with environmental conditions and plant species.

The physiological importance of the PGR5-associated pathway has been extensively investigated in Arabidopsis. Loss of PGR5 severely impairs PSI redox regulation and causes pronounced PSI photoinhibition and growth inhibition under fluctuating light (Suorsa et al., 2012). Conversely, moderate overexpression of PGR5 improves photosynthetic performance and biomass accumulation under fluctuating low-light conditions (Tanigawa et al., 2026), demonstrating that optimizing CET regulation can enhance plant growth in dynamic light environments. In contrast, NDH-deficient Arabidopsis mutants generally exhibit relatively mild growth phenotypes under conventional cultivation conditions. Suorsa et al. (2012) reported much less pronounced effects of NDH deficiency than of PGR5 deficiency under the fluctuating-light conditions examined. These findings have contributed to the view that NDH-dependent CET plays a less prominent physiological role than the PGR5-associated pathway in Arabidopsis.

Nevertheless, several studies have identified environmental conditions under which NDH-dependent CET makes an important contribution to photosynthetic regulation. In Arabidopsis, NDH cooperates with the thylakoid K⁺/H⁺ antiporter KEA3 to optimize photosynthetic induction following prolonged dark adaptation (Basso et al., 2020) and contributes to P700 oxidation during changes in irradiance (Zhou et al., 2023). Important roles for NDH-dependent CET have also been demonstrated in photosynthesis and plant growth at low temperatures (Yamori et al., 2011), in maintaining photosynthetic performance at low irradiance (Yamori et al., 2015), and in sustaining photosynthesis under fluctuating light (Yamori et al., 2016b). Recent studies have further highlighted the contribution of NDH to PSI photoprotection under chilling stress (Takeuchi et al., 2025, 2026). However, pronounced effects of NDH deficiency on plant growth have been reported more consistently in rice (*Oryza sativa* L.) than in Arabidopsis, suggesting that the physiological importance of NDH-dependent CET may differ among plant species (Yamori and Shikanai, 2016).

We recently demonstrated that NDH-deficient rice exhibited reduced biomass accumulation and grain yield under outdoor cultivation conditions (Kodama and Yamori, 2026). Physiological analyses revealed impaired PSI electron transport and CO₂ assimilation, particularly at low temperatures and subsaturating irradiance, together with increased susceptibility to PSI photoinhibition under fluctuating light. However, because outdoor cultivation exposes plants to simultaneous fluctuations in irradiance and temperature, it remains difficult to distinguish the contribution of NDH-dependent CET to photosynthetic regulation under natural light dynamics from its contribution under suboptimal temperature conditions. Moreover, the physiological consequences of NDH deficiency may depend on the extent to which the photosynthetic apparatus acclimates to the light environment experienced during plant development. Thus, the relatively mild growth phenotypes previously reported for NDH-deficient Arabidopsis may not fully reflect the physiological importance of NDH-dependent CET under natural light dynamics. It remains unclear whether light fluctuations alone are sufficient to reveal the contribution of NDH-dependent CET to long-term biomass accumulation in Arabidopsis and how this contribution is associated with photosynthetic acclimation, *pmf* regulation, and PSI photoprotection.

In this study, we investigated how the temporal pattern of irradiance during growth influences the physiological significance of NDH-dependent CET in Arabidopsis. Two independent NDH-deficient mutants, *crr2* and *crr4*, were grown under three light regimes with the same daily light integral and temperature conditions: a light regime with a single prolonged high-light period at midday (steady light), an artificial fluctuating-light regime with regular square-wave transitions (fluctuating light), and a light regime reproducing irradiance fluctuations recorded outdoors (outdoor light). We examined plant growth, photosynthetic gas exchange, PSI and photosystem II (PSII) photochemistry, and *pmf* regulation, together with photosynthetic responses and susceptibility to photoinhibition during prolonged fluctuating-light exposure. By comparing plants grown under these three light regimes, we aimed to determine the contribution of NDH-dependent CET to photosynthetic regulation, acclimation, and plant growth under dynamic light environments.

## Results

### NDH deficiency reduces plant growth under fluctuating light

Wild-type (WT) plants and the NDH-deficient mutants *crr2* and *crr4* were grown under three light regimes with the same daily light integral but contrasting temporal patterns of irradiance (Figure 1). Under steady light, neither leaf area nor shoot dry mass differed significantly among genotypes (Figure 2a, d, g). In contrast, both mutants exhibited significantly smaller leaf areas and lower shoot dry mass than WT under fluctuating and outdoor light (Figure 2b, c, e, f, h, i).

**Figure 1.**
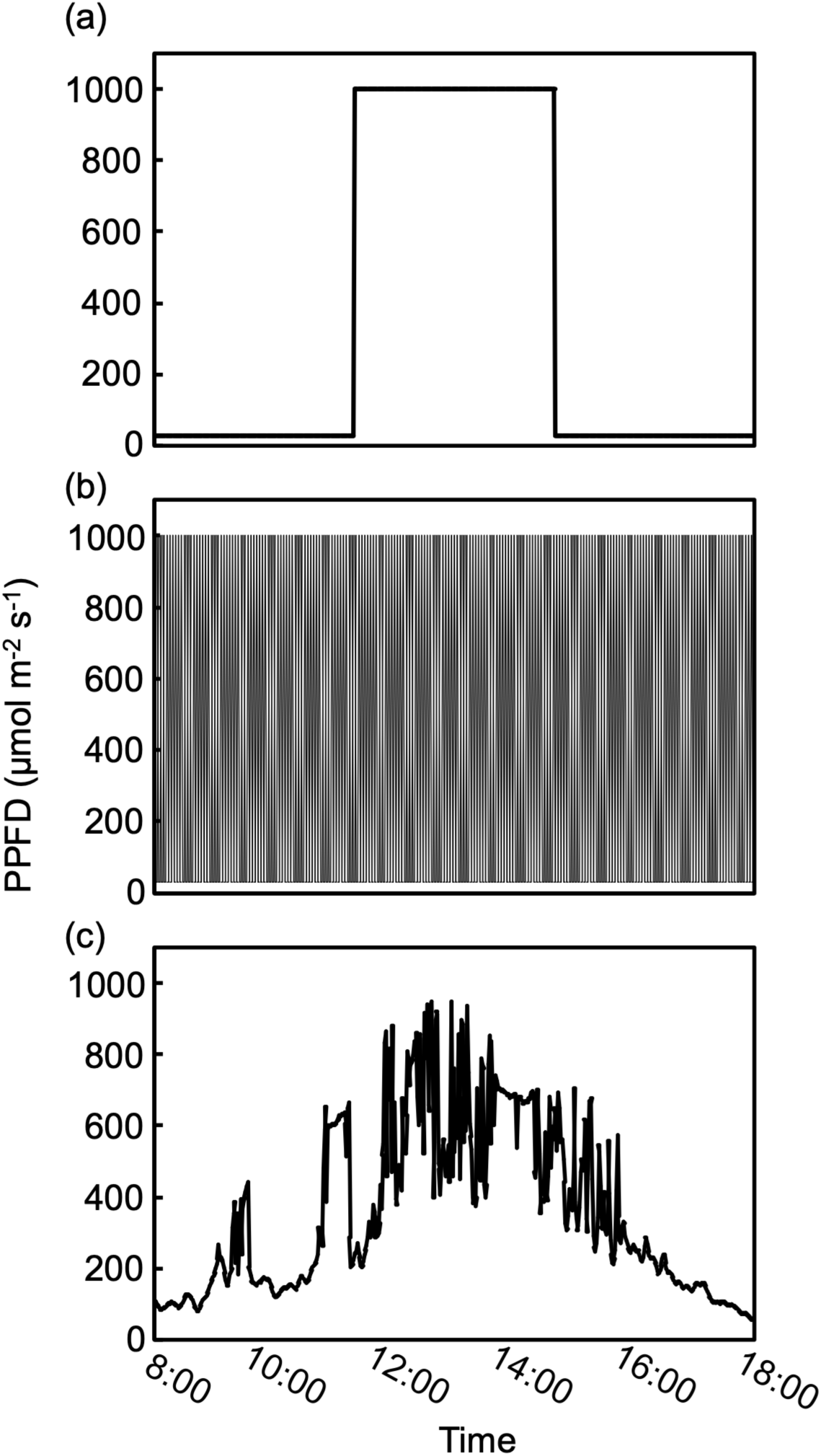
Light regimes used for plant cultivation. Daily changes in photosynthetic photon flux density (PPFD) under the three growth light regimes: (a) steady light, consisting of low light (30 µmol photons m⁻² s⁻¹) with a single prolonged high-light period (1000 µmol photons m⁻² s⁻¹) at midday for 3 h 20 min; (b) fluctuating light, consisting of regular square-wave alternations between high light (1000 µmol photons m⁻² s⁻¹ for 1 min) and low light (30 µmol photons m⁻² s⁻¹ for 2 min); and (c) outdoor light, reproducing the temporal pattern of irradiance recorded outdoors. All three light regimes had a 10-h photoperiod and the same daily light integral.

**Figure 2.**
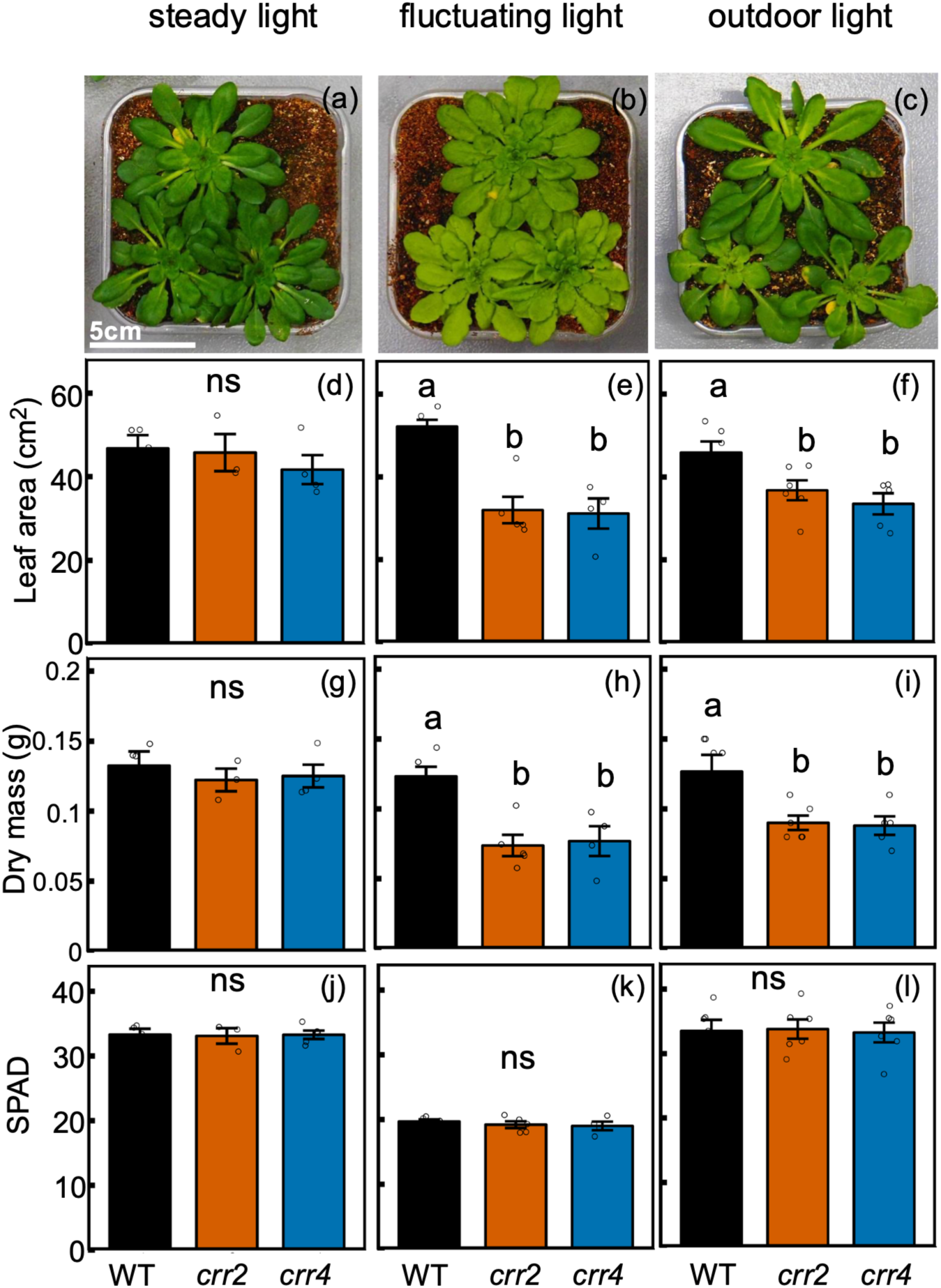
Growth of Arabidopsis plants cultivated under three light regimes. (a–c) Representative WT, *crr2*, and *crr4* plants following four weeks of cultivation under steady light (a), fluctuating light (b), and outdoor light (c). In each panel, WT, *crr2*, and *crr4* are shown at the top, bottom left, and bottom right, respectively. Scale bar = 5 cm. (d–f) Leaf area, (g–i) shoot dry mass, and (j–l) SPAD values of plants grown under steady light (d, g, j), fluctuating light (e, h, k), and outdoor light (f, i, l). Bars represent means ± SE (*n* = 5), and individual data points are shown as circles. Different letters indicate significant differences among genotypes within each growth light regime according to the Tukey–Kramer multiple comparison test (*P* < 0.05). ns, not significant.

SPAD values, an index of leaf chlorophyll content, did not differ significantly among genotypes within any growth light regime (Figure 2j–l). However, SPAD values were numerically approximately 40% lower in plants grown under fluctuating light than in those grown under steady or outdoor light, irrespective of genotype.

### Effects of NDH deficiency on photosynthetic performance depend on the growth light regime

To examine whether the growth reduction in NDH-deficient mutants was associated with impaired carbon assimilation, we measured the light responses of leaf gas exchange. In steady-light-grown plants, CO₂ assimilation rates were significantly lower in both mutants than in WT only at 100 µmol photons m⁻² s⁻¹ (Figure 3a). In contrast, in plants grown under fluctuating or outdoor light, CO₂ assimilation rates were significantly lower in both mutants than in WT across the irradiance range of 100–500 µmol photons m⁻² s⁻¹ (Figure 3b, c).

**Figure 3.**
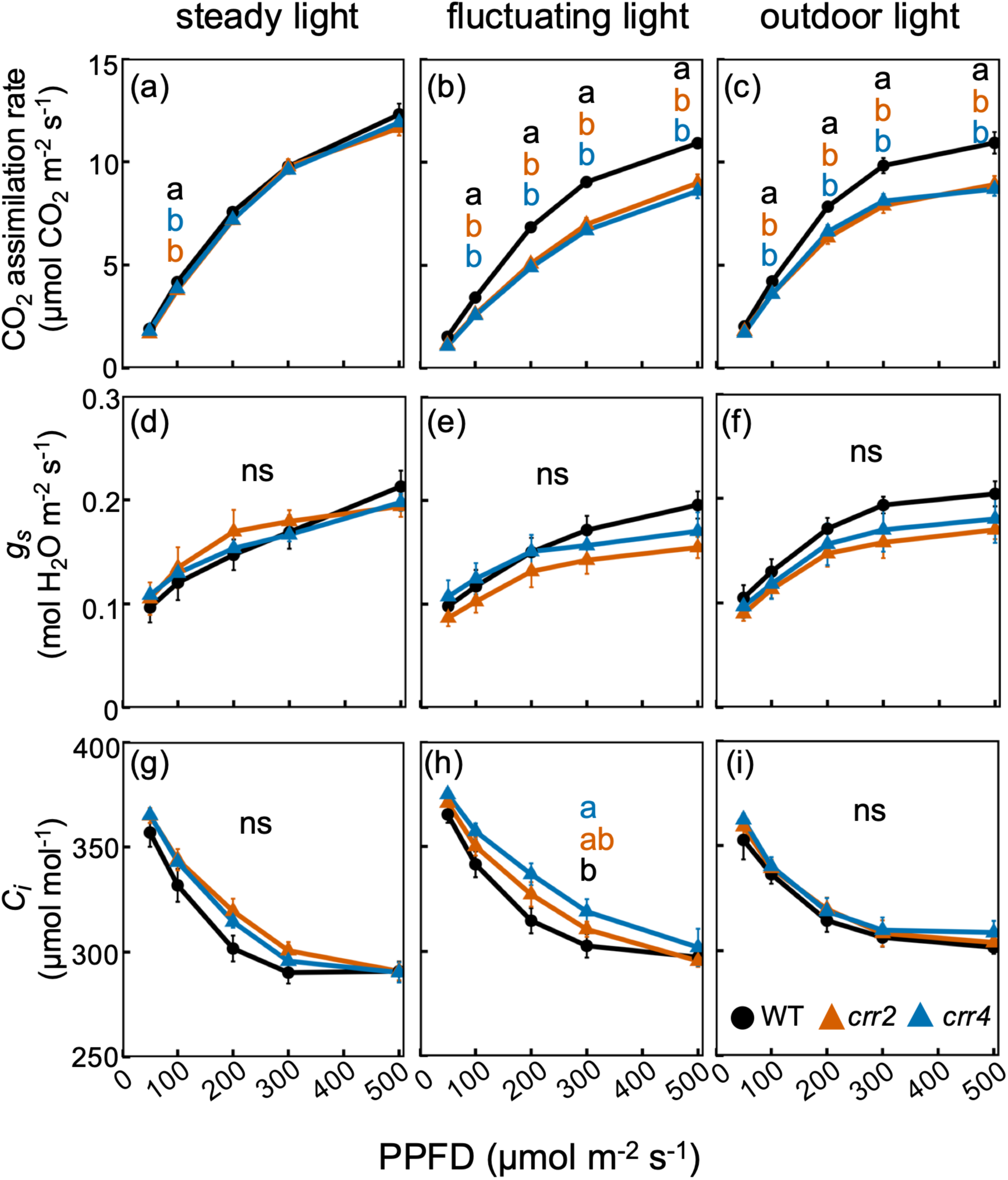
Light responses of leaf gas exchange in Arabidopsis plants grown under three light regimes. (a–c) CO₂ assimilation rate, (d–f) stomatal conductance (*gₛ*), and (g–i) intercellular CO₂ concentration (*Cᵢ*) in WT, *crr2*, and *crr4* plants grown under steady light (a, d, g), fluctuating light (b, e, h), and outdoor light (c, f, i). Data represent means ± SE (*n* = 5). Different letters at each PPFD indicate significant differences among genotypes according to the Tukey–Kramer multiple comparison test (*P* < 0.05). Letters are shown only at PPFDs where significant differences were detected, and their colors correspond to the respective genotypes. ns indicates that no significant differences among genotypes were detected at any measurement PPFD.

Stomatal conductance (*gₛ*) did not differ significantly among genotypes at any measurement irradiance under any growth light regime (Figure 3d–f). Intercellular CO₂ concentration (*Cᵢ*) also showed little variation among genotypes, except at 300 µmol photons m⁻² s⁻¹ in fluctuating-light-grown plants, where Cᵢ was significantly higher in *crr4* than in WT (Figure 3g–i). Thus, the lower CO₂ assimilation rates in the mutants were not accompanied by significant reductions in gₛ or Cᵢ.

Irrespective of the growth light regime, the effective quantum yield of PSI [Y(I)] was significantly lower in both mutants than in WT at 30 and 100 µmol photons m⁻² s⁻¹ (Figure 4a–c). These reductions were accompanied by higher acceptor-side limitation of PSI [Y(NA)] (Figure 4g–i). At higher irradiances, the effects of NDH deficiency on Y(I) depended on the growth light regime. In fluctuating-light-grown plants, Y(I) was significantly lower in both mutants at 300 µmol photons m⁻² s⁻¹ and in *crr2* at 500 µmol photons m⁻² s⁻¹ (Figure 4b). In contrast, no significant differences in Y(I) were detected among genotypes at these irradiances following growth under steady or outdoor light (Figure 4a, c). Donor-side limitation of PSI [Y(ND)] showed little variation among genotypes, except at 300 µmol photons m⁻² s⁻¹ in steady-light-grown plants, where Y(ND) was significantly lower in both mutants than in WT (Figure 4d–f).

**Figure 4.**
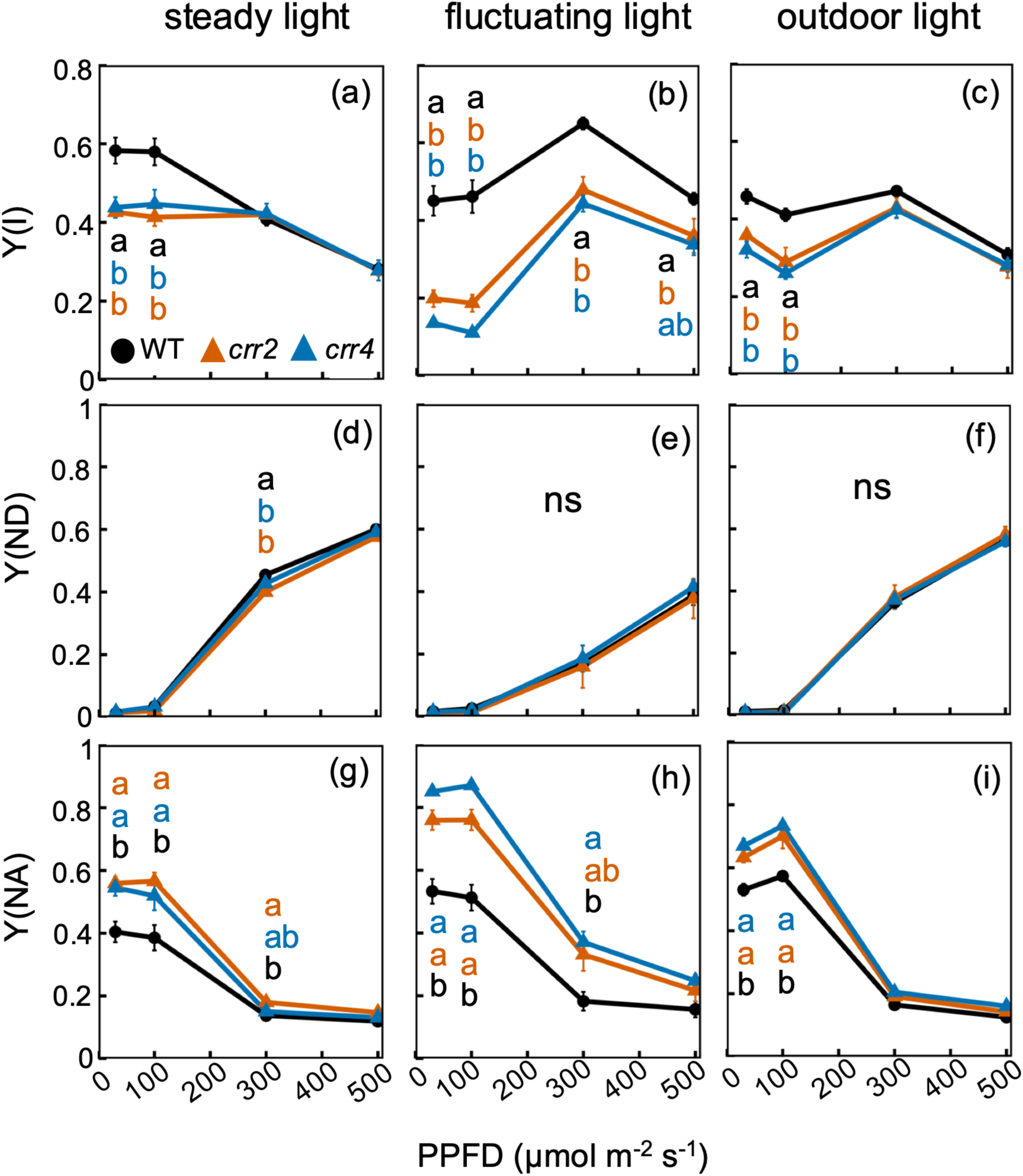
Light responses of PSI photochemistry in Arabidopsis plants grown under three light regimes. (a–c) Effective quantum yield of PSI [Y(I)], (d–f) donor-side limitation of PSI [Y(ND)], and (g–i) acceptor-side limitation of PSI [Y(NA)] in WT, *crr2*, and *crr4* plants grown under steady light (a, d, g), fluctuating light (b, e, h), and outdoor light (c, f, i). Data represent means ± SE (*n* = 5). Different letters at each PPFD indicate significant differences among genotypes according to the Tukey–Kramer multiple comparison test (*P* < 0.05). Letters are shown only at PPFDs where significant differences were detected, and their colors correspond to the respective genotypes. ns indicates that no significant differences among genotypes were detected at any measurement PPFD.

The effective quantum yield of PSII [Y(II)] was significantly lower in both mutants than in WT at 100 µmol photons m⁻² s⁻¹ under all growth light regimes (Figure 5a–c). Following growth under fluctuating or outdoor light, significant reductions in Y(II) were also detected at other irradiances, although the statistical significance of these differences varied between the two mutants. Notably, Y(II) was significantly lower in both mutants at 300 µmol photons m⁻² s⁻¹ following growth under fluctuating or outdoor light, whereas no significant differences were detected at this irradiance following growth under steady light (Figure 5a–c).

**Figure 5.**
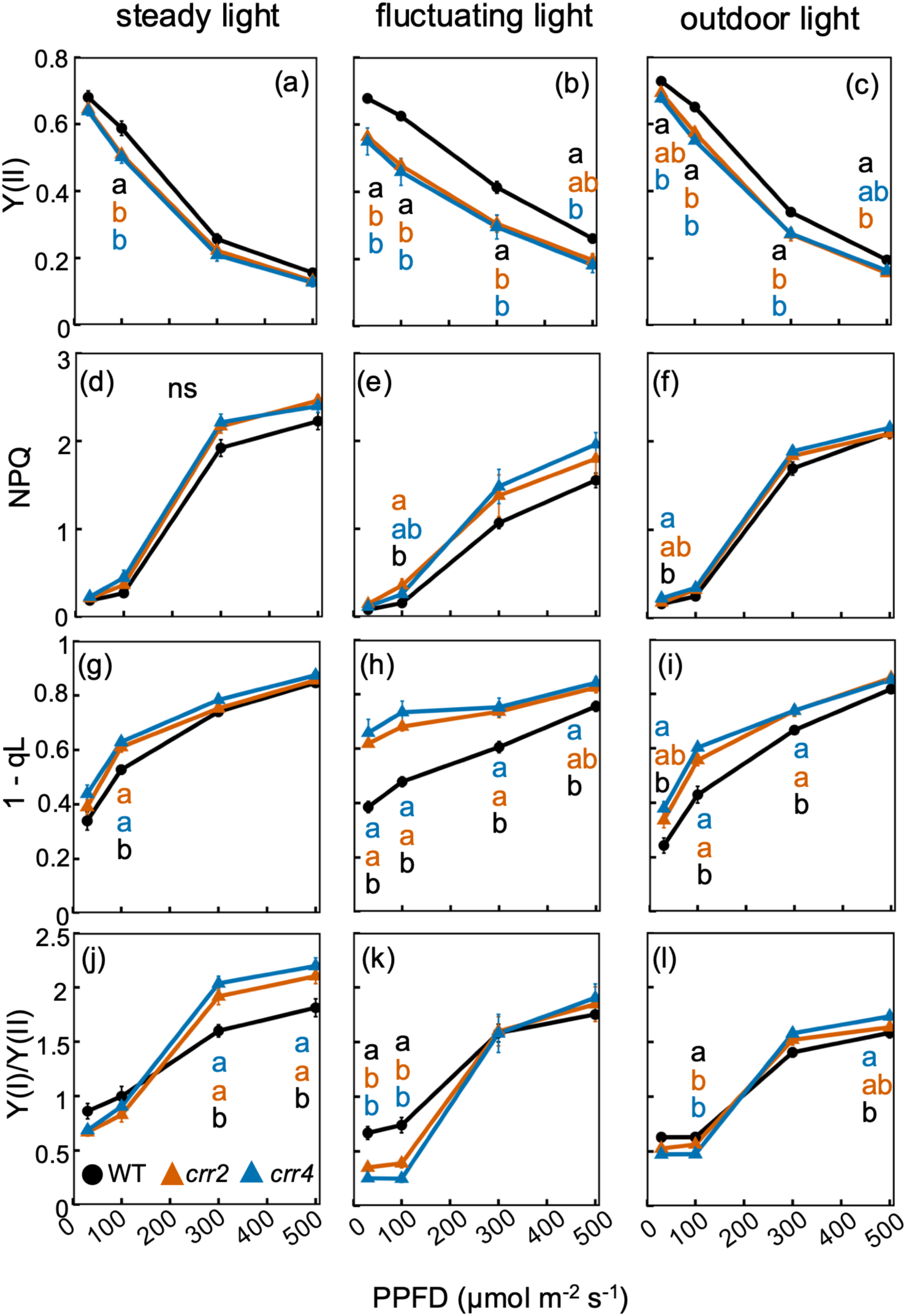
Light responses of PSII photochemistry and the Y(I)/Y(II) ratio in Arabidopsis plants grown under three light regimes. (a–c) Effective quantum yield of PSII [Y(II)], (d–f) non-photochemical quenching (NPQ), (g–i) fraction of closed PSII reaction centers (1 − qL), and (j–l) ratio of the effective quantum yields of PSI and PSII [Y(I)/Y(II)] in WT, *crr2*, and *crr4* plants grown under steady light (a, d, g, j), fluctuating light (b, e, h, k), and outdoor light (c, f, i, l). Data represent means ± SE (*n* = 5). Different letters at each PPFD indicate significant differences among genotypes according to the Tukey–Kramer multiple comparison test (*P* < 0.05). Letters are shown only at PPFDs where significant differences were detected, and their colors correspond to the respective genotypes. ns indicates that no significant differences among genotypes were detected at any measurement PPFD.

NPQ showed relatively small differences among genotypes, although significant differences were detected at low irradiance following growth under fluctuating or outdoor light (Figure 5d–f). The parameter 1 − qL, an indicator of the reduction state of the PSII acceptor side, was significantly higher in both mutants than in WT at 100 µmol photons m⁻² s⁻¹ under all growth light regimes. Following growth under fluctuating or outdoor light, significant increases in 1 − qL were also detected at 30 and 300 µmol photons m⁻² s⁻¹ in one or both mutants (Figure 5g–i).

The Y(I)/Y(II) ratio was significantly lower in both mutants than in WT at 30 and 100 µmol photons m⁻² s⁻¹ following growth under fluctuating light and at 100 µmol photons m⁻² s⁻¹ following growth under outdoor light (Figure 5k, l). In contrast, at 300 and 500 µmol photons m⁻² s⁻¹, Y(I)/Y(II) was significantly higher in both mutants than in WT following growth under steady light (Figure 5j). These increases were largely absent following growth under fluctuating or outdoor light, except in *crr4* at 500 µmol photons m⁻² s⁻¹ following growth under outdoor light (Figure 5k, l).

### Effects of NDH deficiency on thylakoid energization depend on the growth light regime

In steady-light-grown plants, total proton motive force (*pmf*) was significantly lower in both mutants than in WT only at 500 µmol photons m⁻² s⁻¹ (Figure 6a). At this irradiance, the electrical potential component (Δψ) was significantly lower in *crr4*, with a similar tendency in *crr2* (Figure 6d). In contrast, the proton concentration gradient component (ΔpH) did not differ significantly among genotypes at any measurement irradiance (Figure 6g).

**Figure 6.**
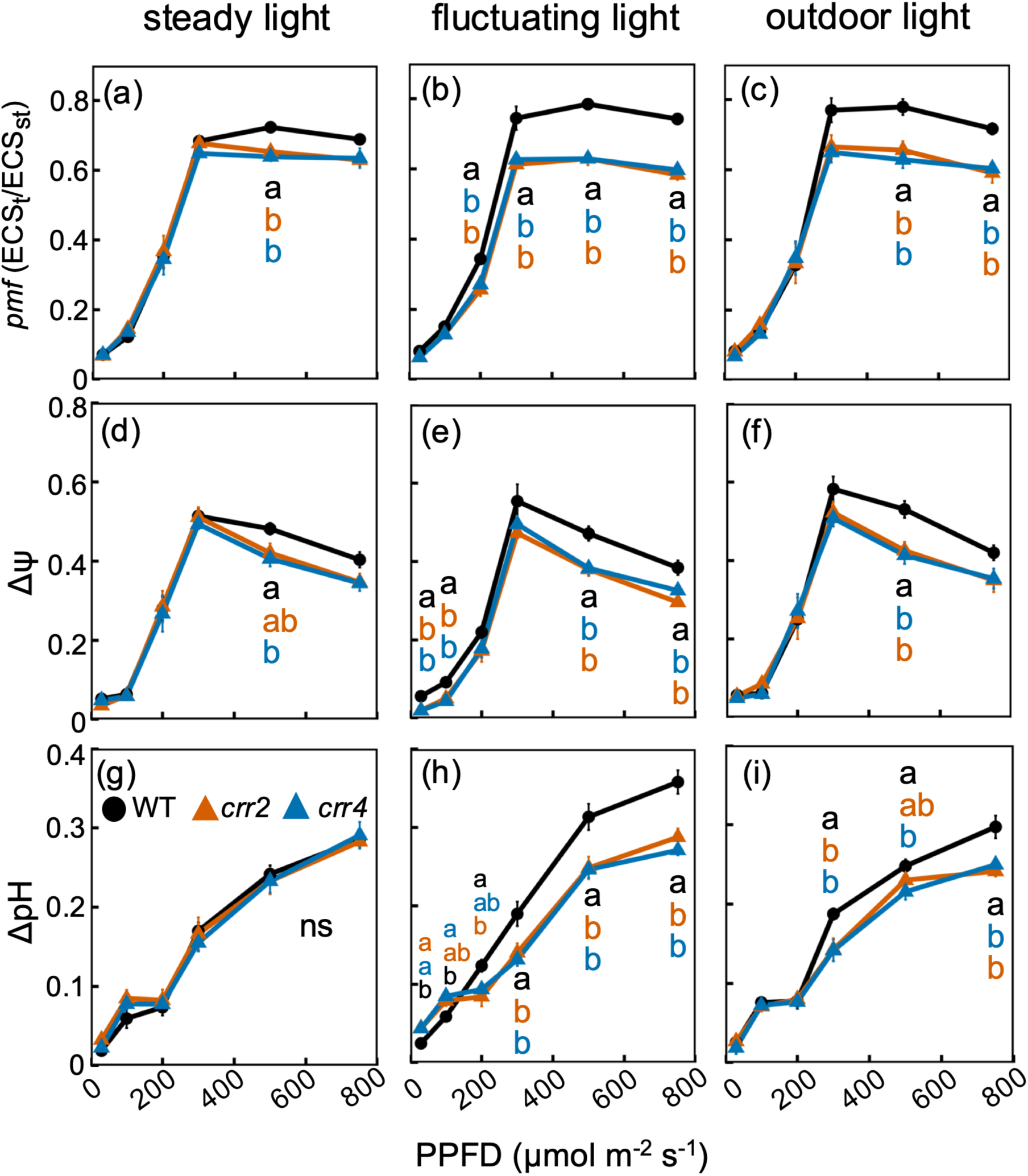
Light responses of proton motive force and its components in Arabidopsis plants grown under three light regimes. (a–c) Total proton motive force (*pmf*), (d–f) electrical potential component (Δψ), and (g–i) proton concentration gradient component (ΔpH) in WT, *crr2*, and *crr4* plants grown under steady light (a, d, g), fluctuating light (b, e, h), and outdoor light (c, f, i). Data represent means ± SE (*n* = 6). Different letters at each PPFD indicate significant differences among genotypes according to the Tukey–Kramer multiple comparison test (*P* < 0.05). Letters are shown only at PPFDs where significant differences were detected, and their colors correspond to the respective genotypes. ns indicates that no significant differences among genotypes were detected at any measurement PPFD.

The effects of NDH deficiency on total *pmf* were more pronounced following growth under fluctuating or outdoor light. In fluctuating-light-grown plants, total *pmf* was significantly lower in both mutants than in WT across the irradiance range of 200–750 µmol photons m⁻² s⁻¹ (Figure 6b). These reductions were accompanied by lower ΔpH at 300–750 µmol photons m⁻² s⁻¹ and lower Δψ at 500 and 750 µmol photons m⁻² s⁻¹ (Figure 6e, h).

In outdoor-light-grown plants, total *pmf* was significantly lower in both mutants than in WT at 500 and 750 µmol photons m⁻² s⁻¹ (Figure 6c). Δψ was significantly lower in both mutants at 500 µmol photons m⁻² s⁻¹ (Figure 6f), whereas ΔpH was significantly lower in both mutants at 300 and 750 µmol photons m⁻² s⁻¹ and in *crr4* at 500 µmol photons m⁻² s⁻¹ (Figure 6i).

Interestingly, although total *pmf* did not differ significantly among genotypes at 30 and 100 µmol photons m⁻² s⁻¹ following growth under fluctuating light, Δψ was significantly lower in both mutants than in WT (Figure 6b, e). In contrast, ΔpH tended to be higher in the mutants at these irradiances, with significant differences in one or both mutants depending on irradiance (Figure 6h). These results indicate that NDH deficiency affected not only total *pmf* but also its partitioning between Δψ and ΔpH.

### Photosynthetic acclimation to different growth light regimes in WT and NDH-deficient mutants

To examine photosynthetic acclimation to different growth light environments, the data in Figures 3–6 were replotted to compare growth light regimes within each genotype (Figures S1–S4). Because SPAD values were substantially lower in plants grown under fluctuating light than in those grown under steady or outdoor light (Figure 2j–l), we initially focused on the comparison between steady-light-grown and outdoor-light-grown plants.

In WT, CO₂ assimilation rates did not differ significantly between steady-light-grown and outdoor-light-grown plants at any measurement irradiance (Figure S1a). In contrast, CO₂ assimilation rates were significantly lower at 300 and 500 µmol photons m⁻² s⁻¹ following growth under outdoor light than following growth under steady light in both NDH-deficient mutants (Figure S1b, c). These reductions were not accompanied by significant decreases in gₛ (Fig. S1e, f). Cᵢ showed some growth-light-dependent differences in *crr4* (Figure S1i).

Despite maintaining comparable CO₂ assimilation rates, WT plants grown under outdoor light exhibited distinct photosynthetic electron transport characteristics compared with those grown under steady light. Y(II) was significantly higher at 30, 100, and 300 µmol photons m⁻² s⁻¹, whereas 1 − qL was significantly lower at 100 and 300 µmol photons m⁻² s⁻¹ (Figure S3a, g). At 300 µmol photons m⁻² s⁻¹, Y(I) was significantly higher and Y(ND) was significantly lower following growth under outdoor light (Figure S2a, d). In contrast, significant differences in Y(I), Y(II), and 1 − qL at 300 µmol photons m⁻² s⁻¹ between steady-light-grown and outdoor-light-grown plants were not detected in either NDH-deficient mutant (Figures S2b, c and S3b, c, h, i).

The Y(I)/Y(II) ratio also differed between growth light regimes. In WT, growth under outdoor light decreased Y(I)/Y(II) at low irradiance, whereas no significant differences were detected between steady-light-grown and outdoor-light-grown plants at 300 or 500 µmol photons m⁻² s⁻¹ (Figure S3j). In contrast, Y(I)/Y(II) at these higher irradiances was significantly lower following growth under outdoor light in both NDH-deficient mutants (Figure S3k, l).

Growth under outdoor light had relatively little effect on total *pmf* compared with growth under steady light. No significant differences in total *pmf* were detected between these two growth light regimes in any genotype (Figure S4a–c). Similarly, Δψ did not differ significantly between these two growth light regimes (Figure S4d–f). However, ΔpH at 750 µmol photons m⁻² s⁻¹ was significantly lower following growth under outdoor light in both NDH-deficient mutants (Figure S4h, i), whereas no significant difference was detected in WT (Figure S4g).

Growth under artificial fluctuating light induced distinct changes in several photosynthetic parameters. In WT, growth under fluctuating light decreased CO₂ assimilation rates at 100 and 200 µmol photons m⁻² s⁻¹, increased Y(I) and Y(II) at 300 and 500 µmol photons m⁻² s⁻¹, and increased ΔpH at 200, 500, and 750 µmol photons m⁻² s⁻¹ relative to growth under steady light (Figures S1a, S2a, S3a, and S4g). The corresponding increases in Y(I) and ΔpH were not statistically significant in the mutants. Growth under fluctuating light also decreased NPQ across all measurement irradiances in WT, whereas significant reductions in NPQ were restricted to higher irradiances in the mutants (Figure S3d–f). Furthermore, Y(ND) was significantly lower at 300 and 500 µmol photons m⁻² s⁻¹ following growth under fluctuating light than following growth under steady light in all genotypes (Figure S2d–f).

### NDH deficiency impairs photosynthetic electron transport during prolonged fluctuating-light exposure

To examine the regulation of photosynthetic electron transport during repeated changes in irradiance, leaves were exposed to successive cycles of low light (30 µmol photons m⁻² s⁻¹) and high light (750 µmol photons m⁻² s⁻¹) for 90 min (Figures 7 and 8).

**Figure 7.**
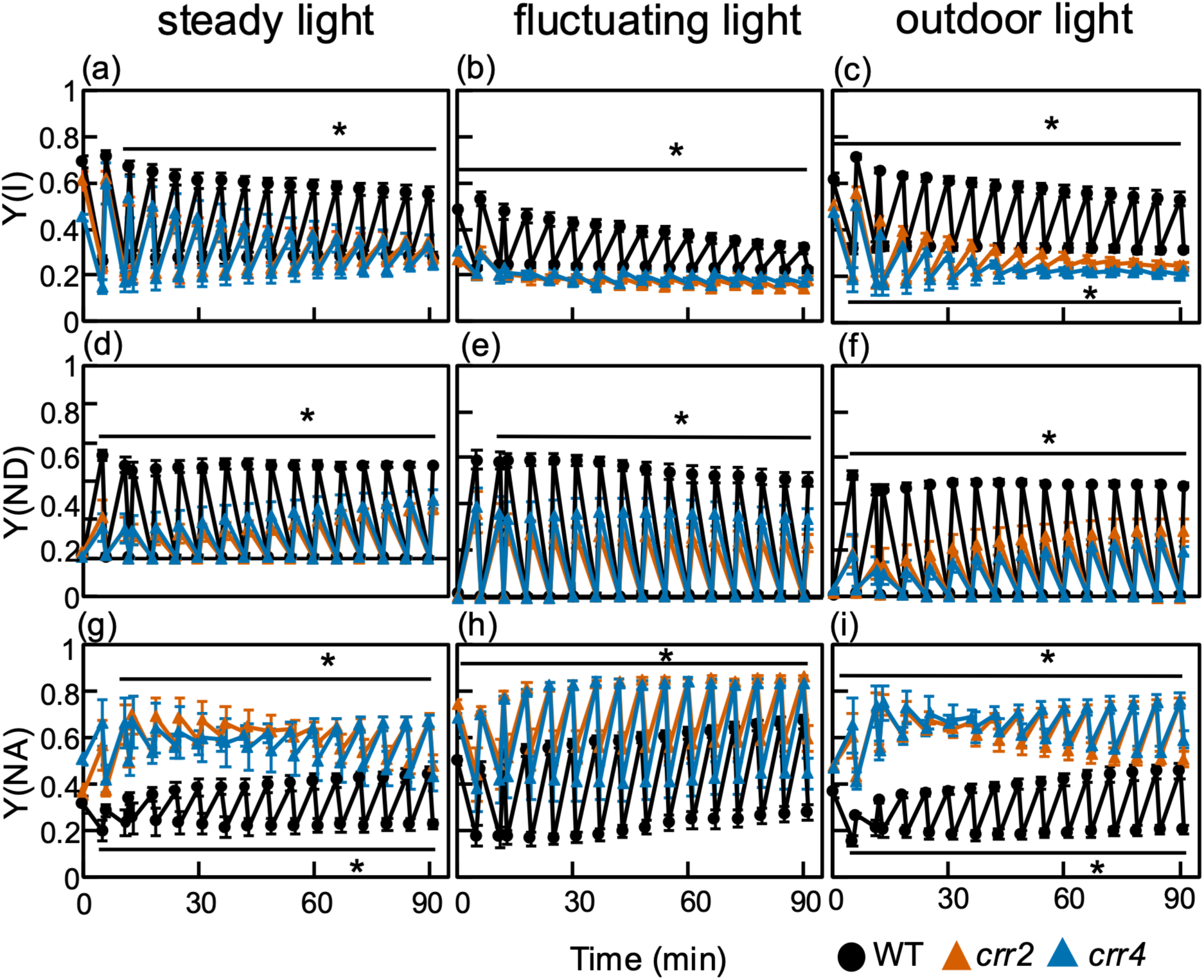
Responses of PSI photochemistry to prolonged fluctuating-light exposure in Arabidopsis plants grown under three light regimes. (a–c) Y(I), (d–f) Y(ND), and (g–i) Y(NA) during repeated cycles of low light (30 µmol photons m⁻² s⁻¹ for 5 min) and high light (750 µmol photons m⁻² s⁻¹ for 1 min) for 90 min in WT, *crr2*, and *crr4* plants grown under steady light (a, d, g), fluctuating light (b, e, h), and outdoor light (c, f, i). Photosynthetic parameters were determined at the end of each low- and high-light phase. Data represent means ± SE (*n* = 5). Asterisks indicate significant differences between WT and both NDH-deficient mutants according to the Tukey–Kramer multiple comparison test (*P* < 0.05). Horizontal lines indicate consecutive measurement time points at which significant differences were detected. Lines above and below the traces correspond to the light phases associated with higher and lower parameter values, respectively.

**Figure 8.**
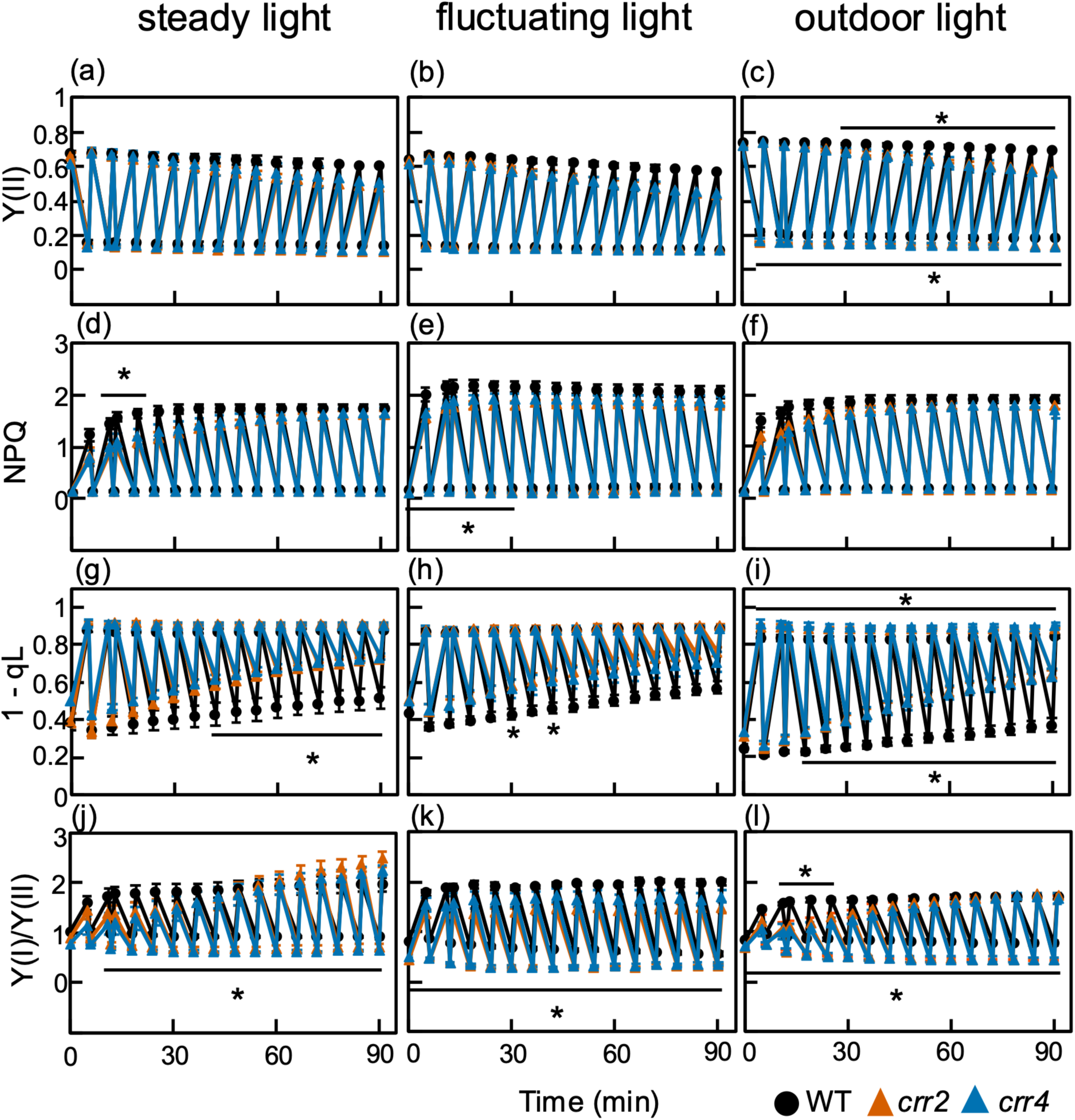
Responses of PSII photochemistry and the Y(I)/Y(II) ratio to prolonged fluctuating-light exposure in Arabidopsis plants grown under three light regimes. (a–c) Y(II), (d–f) NPQ, (g–i) 1 − qL, and (j–l) Y(I)/Y(II) during repeated cycles of low light (30 µmol photons m⁻² s⁻¹ for 5 min) and high light (750 µmol photons m⁻² s⁻¹ for 1 min) for 90 min in WT, *crr2*, and *crr4* plants grown under steady light (a, d, g, j), fluctuating light (b, e, h, k), and outdoor light (c, f, i, l). Photosynthetic parameters were determined at the end of each low- and high-light phase. Data represent means ± SE (*n* = 5). Asterisks indicate significant differences between WT and both NDH-deficient mutants according to the Tukey–Kramer multiple comparison test (*P* < 0.05). Horizontal lines indicate consecutive measurement time points at which significant differences were detected. Lines above and below the traces correspond to the light phases associated with higher and lower parameter values, respectively.

Irrespective of the growth light regime, Y(I) during the low-light phases was lower in both mutants than in WT over successive light fluctuations (Figure 7a–c). In outdoor-light-grown plants, significant reductions in Y(I) were also detected during the high-light phases (Figure 7c). Y(ND) during the high-light phases was significantly lower in both mutants than in WT under all growth light regimes (Figure 7d–f). Y(NA) was significantly higher in the mutants during the low-light phases under all growth light regimes and during the high-light phases following growth under steady or outdoor light (Figure 7g–i).

Y(II) did not differ significantly among genotypes during the fluctuating-light treatment in steady-light-grown or fluctuating-light-grown plants (Figure 8a, b). In contrast, in outdoor-light-grown plants, Y(II) was significantly lower in both mutants than in WT during both the low- and high-light phases over much of the treatment period (Figure 8c). NPQ showed relatively little variation among genotypes, although significant differences were detected during the early stages of the treatment following growth under steady or fluctuating light (Figure 8d–f).

In steady-light-grown and outdoor-light-grown plants, 1 − qL during the low-light phases gradually increased in the mutants over successive cycles and became significantly higher than in WT (Figure 8g, i). In outdoor-light-grown plants, 1 − qL was also significantly higher in both mutants during the high-light phases (Figure 8i). The Y(I)/Y(II) ratio was significantly lower in both mutants during the low-light phases under all growth light regimes. Significant reductions in Y(I)/Y(II) were also detected during the early high-light phases in outdoor-light-grown plants (Figure 8j–l).

### NDH deficiency increases susceptibility to PSI photoinhibition irrespective of the growth light regime

To assess susceptibility to photoinhibition, the maximum quantum yield of PSII (Fᵥ/Fₘ) and the maximum level of oxidizable P700 (Pₘ) were measured before and after the 90-min fluctuating-light treatment.

Before the treatment, neither Fᵥ/Fₘ nor Pₘ differed significantly among genotypes within any growth light regime (Figure S5). However, Pₘ was numerically lower in plants grown under fluctuating light than in those grown under steady or outdoor light, irrespective of genotype (Figure S5d–f).

Following the fluctuating-light treatment, Fᵥ/Fₘ remained close to its initial value in all genotypes, with no significant differences among genotypes under any growth light regime (Figure 9a–c). In contrast, Pₘ declined to approximately 60–80% of its initial value in the mutants, whereas it remained above 90% in WT. The relative Pₘ values after the treatment were significantly lower in both mutants than in WT under all growth light regimes (Figure 9d–f). These results indicate that NDH deficiency increased susceptibility to PSI photoinhibition irrespective of the growth light regime, with little accompanying PSII photoinhibition.

**Figure 9.**
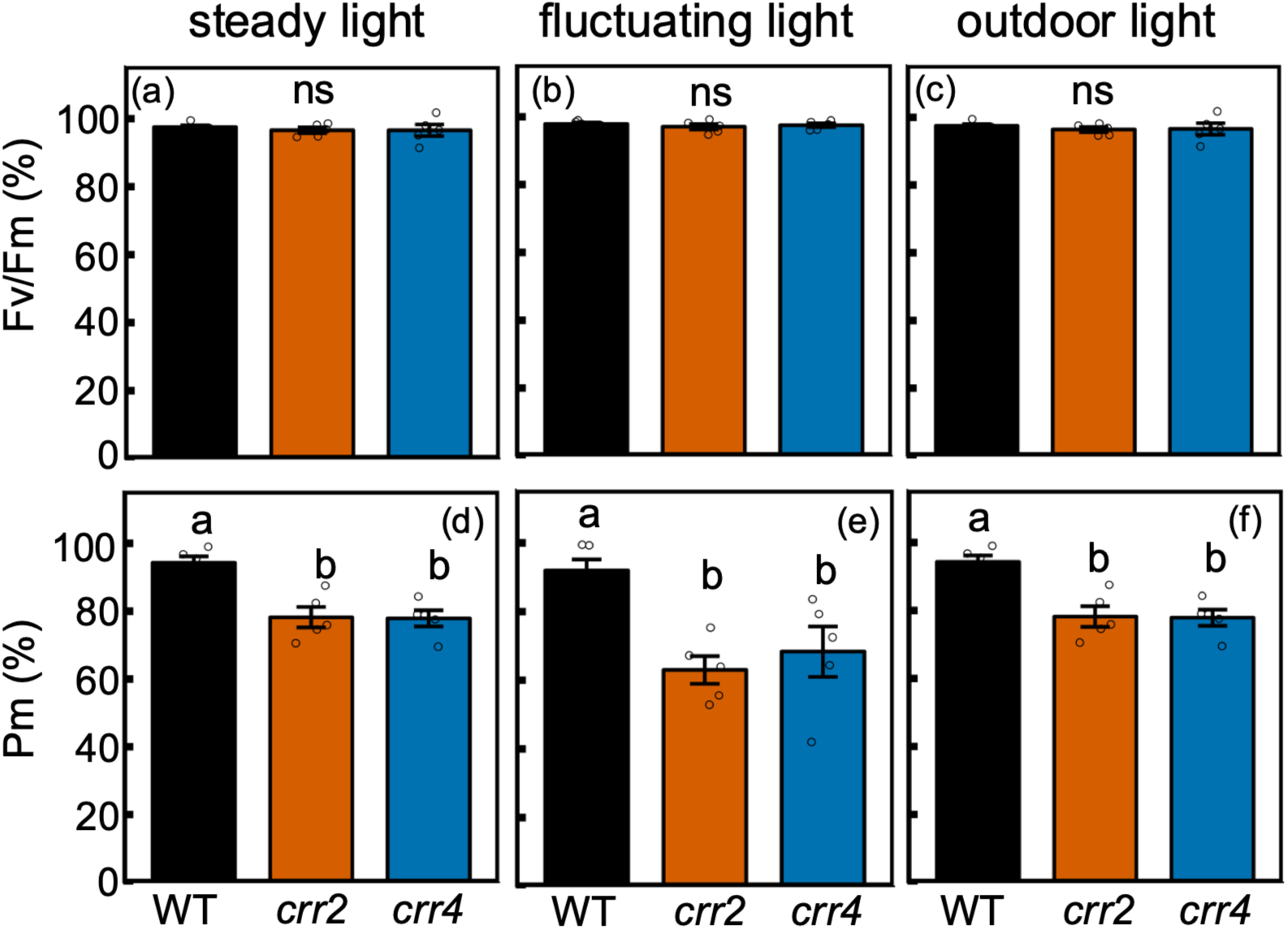
Susceptibility of PSII and PSI to fluctuating-light-induced photoinhibition in Arabidopsis plants grown under three light regimes. (a–c) Maximum quantum yield of PSII (Fᵥ/Fₘ) and (d–f) maximum level of oxidizable P700 (Pₘ) following the 90-min fluctuating-light treatment shown in Figures 7 and 8 in WT, *crr2*, and *crr4* plants grown under steady light (a, d), fluctuating light (b, e), and outdoor light (c, f). Data are expressed as percentages of the corresponding values before the fluctuating-light treatment. Bars represent means ± SE (*n* = 5), and individual data points are shown as circles. Different letters indicate significant differences among genotypes within each growth light regime according to the Tukey–Kramer multiple comparison test (*P* < 0.05). ns, not significant.

## Discussion

### NDH-dependent cyclic electron transport sustains plant growth under dynamic light regimes

The present study demonstrates that NDH-dependent cyclic electron transport (CET) plays an important role in sustaining plant growth under dynamic light regimes, even in Arabidopsis, where its physiological contribution has generally been considered limited. Although NDH-deficient mutants (*crr2* and *crr4*) exhibited growth comparable to WT under steady light, both mutants showed significantly reduced leaf area and shoot dry mass under fluctuating and outdoor light (Figure 2). Because plants were grown under the same temperature conditions and received the same daily light integral, these findings highlight the importance of the temporal pattern of irradiance in determining the physiological consequences of NDH deficiency.

These results extend our previous findings in rice to Arabidopsis. NDH-dependent CET contributes to photosynthetic performance and plant growth at low temperatures, at low irradiance, and under fluctuating light (Yamori et al., 2011, 2015, 2016b). More recently, we demonstrated that NDH-deficient rice exhibited reduced biomass accumulation and grain yield under outdoor cultivation conditions (Kodama and Yamori, 2026). Although outdoor cultivation exposes plants to simultaneous fluctuations in irradiance and temperature, the present study demonstrates that light dynamics alone, without concurrent differences in the imposed temperature regime, are sufficient to reveal the importance of NDH-dependent CET for plant growth in Arabidopsis. Thus, the apparent differences in the physiological importance of NDH-dependent CET between Arabidopsis and rice may partly reflect differences in cultivation conditions rather than intrinsic differences between species alone.

Previous studies have generally reported relatively mild growth phenotypes in NDH-deficient Arabidopsis under conventional cultivation conditions and some artificial fluctuating-light regimes (Munekage et al., 2004; Suorsa et al., 2012; Yamori and Shikanai, 2016). In the present study, NDH deficiency had little effect on plant growth under steady light despite daily exposure to 1000 µmol photons m⁻² s⁻¹ for more than 3 h, whereas substantial growth reductions were observed when high-light periods were repeatedly interspersed with low-light periods (Figures 1 and 2). A similar dependence of growth phenotypes on the growth light environment has been reported in Arabidopsis with altered stomatal opening responses (Kimura et al., 2020). These findings suggest that repeated changes in irradiance, rather than exposure to high irradiance alone, are particularly important in revealing the physiological contributions of photosynthetic regulatory mechanisms. Conventional cultivation conditions may therefore underestimate their physiological importance in natural environments.

### Growth light regimes influence the physiological contribution of NDH-dependent CET to photosynthetic regulation

The growth reductions observed in NDH-deficient mutants were accompanied by impaired CO₂ assimilation and photosynthetic electron transport (Figures 3–5) and alterations in thylakoid energization (Figure 6). Whereas photosynthetic defects were most apparent at low irradiance following growth under steady light, they extended across a broader range of irradiances following growth under fluctuating or outdoor light. These findings suggest that the physiological consequences of NDH deficiency depend on both the instantaneous irradiance and the light environment experienced during plant development.

At 100 µmol photons m⁻² s⁻¹, NDH-deficient mutants exhibited lower CO₂ assimilation rates, Y(I), and Y(II), together with higher Y(NA) and 1 − qL, irrespective of the growth light regime (Figures 3–5). These results are consistent with the contribution of NDH-dependent CET to P700 oxidation during changes in irradiance in Arabidopsis (Zhou et al., 2023) and to the maintenance of PSI electron transport and CO₂ assimilation at low irradiance in rice (Yamori et al., 2015, 2016b; Kodama and Yamori, 2026). At low irradiance, Rubisco can be partially deactivated (Yamori et al., 2012; Carmo-Silva and Salvucci, 2013), and the thylakoid proton motive force (*pmf*) can be relatively low (Takizawa et al., 2007). Under these conditions, NDH-dependent CET may facilitate the reoxidation of reduced ferredoxin and support thylakoid energization. Although total *pmf* did not differ significantly among genotypes at 100 µmol photons m⁻² s⁻¹ (Figure 6), the increased Y(NA) and 1 − qL suggest that NDH-dependent CET contributes to maintaining the redox balance of the photosynthetic electron transport chain at low irradiance.

At moderate irradiance, reductions in CO₂ assimilation and Y(II), together with increases in 1 − qL, were more evident in NDH-deficient mutants following growth under fluctuating or outdoor light (Figures 3 and 5). The reductions in CO₂ assimilation were not accompanied by significant decreases in stomatal conductance or intercellular CO₂ concentration, suggesting the involvement of non-stomatal limitations (Figure 3). Reductions in total *pmf* and ΔpH were also more pronounced following growth under fluctuating or outdoor light (Figure 6). However, Y(I) at moderate irradiance was relatively unaffected by NDH deficiency in outdoor-light-grown plants (Figure 4c), suggesting that impaired CO₂ assimilation cannot be explained solely by reduced PSI photochemical yield.

Although NDH deficiency would be expected to decrease electron input from reduced ferredoxin into the plastoquinone pool, the mutants exhibited higher 1 − qL under several measurement conditions (Figure 5g–i). This apparent discrepancy may reflect impaired coordination between photosynthetic electron transport and downstream metabolism. CET contributes to balancing the ATP and NADPH requirements of CO₂ fixation and photorespiration (Kramer and Evans, 2011; Degen and Johnson, 2024). Because NDH couples electron transfer to proton translocation (Strand et al., 2017), the lower *pmf* observed in mutants grown under fluctuating or outdoor light may affect ATP production and carbon assimilation. However, ATP synthesis depends on both *pmf* and proton conductivity through ATP synthase (Degen et al., 2026). Direct measurements of proton flux and chloroplast energy balance are therefore required to establish whether altered ATP production contributes to the observed photosynthetic defects.

NDH deficiency also altered *pmf* partitioning. Following growth under steady light, ΔpH was maintained despite a reduction in total *pmf* at 500 µmol photons m⁻² s⁻¹ (Figure 6a, d, g). Following growth under fluctuating light, the mutants exhibited lower Δψ and tended to exhibit higher ΔpH at low irradiance, whereas ΔpH was reduced at higher irradiances following growth under both fluctuating and outdoor light (Figure 6). These changes may involve alterations in thylakoid ion transport, which regulates *pmf* partitioning (Armbruster et al., 2014). The previously demonstrated cooperation between NDH and the K⁺/H⁺ antiporter KEA3 during photosynthetic induction (Basso et al., 2020) highlights the importance of coordination between electron transport and ion transport. However, the mechanisms underlying the altered *pmf* partitioning remain to be established.

### NDH-dependent CET contributes to PSI redox regulation and photoprotection under fluctuating light

During prolonged fluctuating-light exposure, NDH-deficient mutants exhibited lower Y(I) and higher Y(NA) during the low-light phases and lower Y(ND) during the high-light phases, irrespective of the growth light regime (Figure 7). These observations suggest that NDH-dependent CET contributes to PSI redox regulation during repeated changes in irradiance. Impaired P700 oxidation during the high-light phases may partly reflect persistent acceptor-side over-reduction from the preceding low-light phases and insufficient lumen acidification following increases in irradiance (Huang et al., 2019; Shi et al., 2022; Degen and Johnson, 2024). The potential benefits of alleviating PSI acceptor-side over-reduction are also supported by the improved photosynthetic performance and plant growth observed following treatment with anthraquinone derivatives possessing electron-accepting properties under high-light stress (Qu et al., 2025).

By supporting lumen acidification, NDH-dependent CET may promote photosynthetic control at the cytochrome *b₆f* complex, thereby restricting electron delivery to PSI. A drastic reduction in cytochrome *b₆f* abundance protects PSI against fluctuating-light-induced photoinhibition at the expense of photosynthetic capacity (Kono et al., 2025), whereas maintaining electron transport capacity is important for biomass production and grain yield (Yamori et al., 2016a). NDH-dependent CET may contribute to balancing photoprotection and photosynthetic capacity through its effects on thylakoid energization. However, because *pmf* was measured under steady-state conditions (Figure 6), its dynamic regulation during fluctuating-light exposure remains to be determined.

Following prolonged fluctuating-light exposure, Pₘ declined to approximately 60–80% of its initial value in the NDH-deficient mutants, whereas Fᵥ/Fₘ remained largely unaffected (Figure 9). These findings are consistent with the susceptibility of PSI to photoinhibition under conditions of acceptor-side over-reduction (Sonoike, 2011; Takagi et al., 2016). Recent studies have also demonstrated the importance of NDH function and the PSI–NDH supercomplex in protecting PSI against chilling-induced photoinhibition (Takeuchi et al., 2025, 2026). Together with the present findings, these studies highlight the protective role of NDH-dependent CET under environmental conditions that challenge the balance between electron supply and downstream utilization.

Importantly, NDH deficiency increased susceptibility to PSI photoinhibition irrespective of the growth light regime (Figure 9), whereas significant growth reductions were observed only following growth under fluctuating or outdoor light (Figure 2). Furthermore, initial Pₘ did not differ significantly among genotypes within any growth light regime (Figure S5d–f). Thus, increased susceptibility to PSI photoinhibition alone is unlikely to fully explain the growth phenotype of NDH-deficient mutants. Growth reductions may instead arise partly from cumulative decreases in carbon assimilation across a broader range of irradiances following acclimation to dynamic light (Figure 3), potentially exacerbated by episodes of PSI photoinhibition. Monitoring CO₂ assimilation and PSI activity throughout plant development will help clarify the relative contributions of these processes to biomass accumulation.

### Natural light dynamics and artificial light fluctuations induce distinct photosynthetic acclimation responses

Despite delivering the same daily light integral, artificial fluctuating light and natural-light-mimicking fluctuations induced distinct photosynthetic acclimation responses. Plants grown under artificial fluctuating light exhibited approximately 40% lower SPAD values and numerically lower Pₘ than plants grown under steady or outdoor light, irrespective of genotype (Figures 2j–l and S5d–f). In WT, artificial fluctuating light decreased CO₂ assimilation at low to moderate irradiance despite increasing Y(I) and Y(II) at higher irradiances, whereas outdoor-light-grown plants maintained CO₂ assimilation rates comparable to those of steady-light-grown plants (Figures S1a, S2a, and S3a). These findings demonstrate that regular square-wave light fluctuations do not necessarily reproduce the acclimation responses induced by natural light dynamics (Vialet-Chabrand et al., 2017; Morales and Kaiser, 2020).

Reduced chlorophyll content, altered leaf absorptance, and changes in photosynthetic protein abundance have previously been reported following exposure to fluctuating light (Alter et al., 2012; Vialet-Chabrand et al., 2017; Niedermaier et al., 2020). The lower Pₘ observed in artificial fluctuating-light-grown plants may therefore reflect acclimatory changes in functional PSI abundance, although contributions from PSI photoinhibition and altered leaf optical properties cannot be excluded. Differences in leaf light absorption should also be considered when interpreting the higher photochemical yields observed at some irradiances, as these do not necessarily indicate higher absolute electron transport rates.

In contrast, steady-light-grown and outdoor-light-grown plants exhibited comparable SPAD values (Figure 2j, l). In WT, growth under outdoor light increased Y(II) and decreased 1 − qL at low to moderate irradiance, while increasing Y(I) and decreasing Y(ND) at 300 µmol photons m⁻² s⁻¹ (Figures S2 and S3), without significant reductions in CO₂ assimilation or pmf (Figures S1 and S4). Several of these acclimatory adjustments were not statistically significant in NDH-deficient mutants. Furthermore, CO₂ assimilation and ΔpH at higher irradiances were lower in the mutants following growth under outdoor light than following growth under steady light (Figures S1 and S4). These observations suggest that NDH-dependent CET contributes to maintaining photosynthetic performance during acclimation to natural light dynamics.

The importance of these acclimatory responses was further highlighted by the pronounced reductions in PSI and PSII photochemical yields and the increased reduction of the PSII acceptor side in outdoor-light-grown mutants during prolonged fluctuating-light exposure (Figures 7 and 8). Acclimation to fluctuating or natural light can alter the capacity for dynamic photosynthetic regulation (Yin and Johnson, 2000; Athanasiou et al., 2010; Schumann et al., 2017), which requires coordination between processes operating on different time scales (Yamori, 2016). Our findings suggest that NDH-dependent CET contributes not only to short-term photosynthetic regulation but also to the maintenance of photosynthetic performance following long-term acclimation to natural light dynamics. However, further analyses of genotype-by-growth-light interactions are required to establish the extent to which NDH deficiency alters specific acclimatory responses.

In conclusion, our findings reveal a greater physiological importance of NDH-dependent CET in Arabidopsis than previously recognized and highlight the importance of the temporal pattern of irradiance during plant growth in evaluating photosynthetic regulatory mechanisms. Together with previous studies demonstrating the benefits of improving stomatal opening, Rubisco activation, and PGR5-associated CET under fluctuating light (Kimura et al., 2020; Yamori et al., 2026; Tanigawa et al., 2026), the present findings emphasize the importance of coordinated regulation of CO₂ diffusion, carbon metabolism, and photosynthetic electron transport for sustaining plant productivity under natural light dynamics.

## Materials and Methods

### Plant materials and growth conditions

*Arabidopsis thaliana* (L.) Heynh. wild-type (WT; Columbia *gl1*) plants and two mutants lacking the NDH complex, *crr2-2* lacking CRR2 (At3g46790; Hashimoto et al., 2003) and *crr4-3* lacking CRR4 (At2g45350; Kotera et al., 2005), were used in this study.

Plants were grown in pots containing a 1:1 mixture of vermiculite and nutrient-rich soil (Metromix 350, Hyponex Japan), supplemented with 0.27 g of solid fertilizer (Osmocote Exact Standard Mini 16-8-11 M-34, Everris). The growth room was maintained at daytime temperatures of 23–25 °C, nighttime temperatures of 18–20 °C, and a relative humidity of 60%. For the first three weeks, plants were grown at a photosynthetic photon flux density (PPFD) of 150 µmol photons m⁻² s⁻¹ under a 10-h photoperiod. Subsequently, plants were transferred to a cultivation system consisting of a regulated DC power supply (PSW-360L40, TEXIO) and an LED floodlight (LD-408A, GOODGOODS). Irradiance was controlled at 1-min intervals using Excel VBA.

Plants were grown for an additional four weeks under three light regimes with the same daily light integral: (i) a light regime consisting of low light (30 µmol photons m⁻² s⁻¹) with a single prolonged high-light period (1000 µmol photons m⁻² s⁻¹) at midday for 3 h 20 min (hereafter referred to as steady light); (ii) an artificial fluctuating-light regime consisting of regular square-wave alternations between high light (1000 µmol photons m⁻² s⁻¹ for 1 min) and low light (30 µmol photons m⁻² s⁻¹ for 2 min) (fluctuating light); and (iii) a natural-light-mimicking regime reproducing the temporal pattern of irradiance recorded outdoors by adjusting irradiance at 1-min intervals (outdoor light) (Figure 1). All three light regimes had a 10-h photoperiod from 08:00 to 18:00.

After seven weeks of cultivation, fully expanded mature leaves were used for photosynthetic measurements and determination of SPAD values. SPAD values were measured using a chlorophyll meter (SPAD-502Plus, Konica Minolta). Subsequently, aboveground tissues were harvested and scanned, and leaf area was determined from the scanned images using ImageJ software. The harvested tissues were oven-dried at 80 °C for five days to determine shoot dry mass.

### Chlorophyll fluorescence and P700 absorbance measurements

Chlorophyll fluorescence and P700 absorbance changes were measured simultaneously in fully expanded mature leaves using a Dual-PAM-100 measuring system (Walz). After 30 min of dark adaptation, a measuring light was applied to determine the minimum chlorophyll fluorescence in the dark (F₀), and a saturating pulse (6000 µmol photons m⁻² s⁻¹, 500 ms) was applied to determine the maximum chlorophyll fluorescence (Fₘ). Under actinic light, the minimum chlorophyll fluorescence (F₀′), maximum chlorophyll fluorescence (Fₘ′), and steady-state chlorophyll fluorescence (Fₛ) were determined at PPFDs of 30, 100, 300, and 500 µmol photons m⁻² s⁻¹.

The maximum quantum yield of PSII [Fᵥ/Fₘ = (Fₘ − F₀)/Fₘ], effective quantum yield of PSII [Y(II) = (Fₘ′ − Fₛ)/Fₘ′], photochemical quenching [qP = (Fₘ′ − Fₛ)/(Fₘ′ − F₀′)], non-photochemical quenching [NPQ = (Fₘ − Fₘ′)/Fₘ′], and fraction of open PSII reaction centers [qL = qP × (F₀′/Fₛ)] were calculated as described previously (Genty et al., 1989; Hendrickson et al., 2004; Kramer et al., 2004). The parameter 1 − qL was used as an indicator of the reduction state of the PSII acceptor side.

The redox state of P700 was monitored from the differential absorbance at 830 and 875 nm. The maximum level of oxidizable P700 (Pₘ) was determined by applying a saturating pulse under far-red illumination. Subsequently, the maximum level of oxidizable P700 under actinic light (Pₘ′) and the steady-state level of oxidized P700 (P) were determined. The effective quantum yield of PSI [Y(I) = (Pₘ′ − P)/Pₘ], donor-side limitation of PSI [Y(ND) = P/Pₘ], and acceptor-side limitation of PSI [Y(NA) = (Pₘ − Pₘ′)/Pₘ] were calculated according to Klughammer and Schreiber (1994). The ratio of Y(I) to Y(II) was calculated to evaluate the relative photochemical activities of PSI and PSII.

### Gas exchange measurements

Leaf gas exchange was measured in fully expanded mature leaves using a portable gas exchange system (LI-6800, LI-COR). Plants were dark-adapted overnight before measurements of the light responses of CO₂ assimilation rate, stomatal conductance (*gₛ*), and intercellular CO₂ concentration (*Cᵢ*). Measurements were performed at PPFDs of 50, 100, 200, 300, and 500 µmol photons m⁻² s⁻¹, a relative humidity of 65%, a chamber temperature of 23 °C, a CO₂ concentration of 400 µmol mol⁻¹, and an air flow rate of 500 µmol s⁻¹.

### Electrochromic shift measurements

Electrochromic shift (ECS) signals were monitored using a Dual-PAM-100 equipped with a P515/535 module (Walz). Plants were dark-adapted overnight, and fully expanded mature leaves were used for measurements. The total amplitude of the light-induced ECS signal (ECSₜ), which reflects the total pmf across the thylakoid membrane, was estimated from the relaxation of the ECS signal during a dark interval following 15–20 min of illumination at each actinic irradiance. ECSₜ was normalized to the amplitude of the ECS signal induced by a single-turnover flash (ECSₛₜ), which was determined before the light-response measurements (Sacksteder and Kramer, 2000). The electrical potential (Δψ) and proton concentration gradient (ΔpH) components of *pmf* were estimated from the relaxation kinetics of the ECS signal during dark intervals (Cruz et al., 2001; Kono et al., 2025).

### Fluctuating-light treatments

Chlorophyll fluorescence and P700 absorbance changes during fluctuating-light treatments were measured using a Dual-PAM-100 as described above. After 30 min of dark adaptation, leaves were exposed to 15 successive cycles of low light (30 µmol photons m⁻² s⁻¹ for 5 min) and high light (750 µmol photons m⁻² s⁻¹ for 1 min), resulting in a total treatment duration of 90 min. Irradiance was controlled using the Dual-PAM software. Saturating pulses were applied at the end of each low- and high-light phase to determine photosynthetic parameters.

Following the fluctuating-light treatment, plants were dark-adapted for 30 min, and Fᵥ/Fₘ and Pₘ were determined to assess photoinhibition of PSII and PSI, respectively. The values obtained after the treatment were expressed as percentages of the corresponding values before the treatment.

### Statistical analysis

Statistical analyses were performed using JMP software (version 19.1.5). Differences among genotypes within each growth light regime and among growth light regimes within each genotype were evaluated using one-way analysis of variance (ANOVA), followed by the Tukey–Kramer multiple comparison test. Differences were considered statistically significant at *P* < 0.05. Data are presented as means ± standard error (SE). Each biological replicate was a different plant.

## Disclosure of AI Use

We used Claude (Anthropic) to assist with English-language drafting and editing, literature searches, and checking consistency between the text and figures. The authors reviewed and edited the content as needed and take full responsibility for the content of the manuscript.

## Data Availability Statement

The data supporting the findings of this study are available within the article and its Supporting Information.

## Availability of Materials

The plant materials used in this study are available from the corresponding author upon reasonable request.

## Acknowledgements

This work was supported by JSPS KAKENHI (grant number 21H02171 to WY).

## Author Contributions

HK and WY conceived and designed the research. HK performed the experiments and analyzed the data. HK and WY interpreted the results and wrote and revised the manuscript. Both authors approved the final version of the manuscript.

## Supporting Information

Additional Supporting Information may be found in the online version of this article.

Figure S1. Effects of the growth light regime on leaf gas exchange in each genotype.

Figure S2. Effects of the growth light regime on PSI photochemistry in each genotype.

Figure S3. Effects of the growth light regime on PSII photochemistry and the Y(I)/Y(II) ratio in each genotype.

Figure S4. Effects of the growth light regime on proton motive force and its components in each genotype.

Figure S5. Maximum quantum yield of PSII and maximum level of oxidizable P700 before the fluctuating-light treatment.

