## Supporting Information FigureS1-S5 for "Cyclic electron transport via NADH dehydrogenase-like complex supports photosynthetic acclimation and plant growth under natural light dynamics in Arabidopsis"

**Title**

Wataru Yamori, Institute for Sustainable Agro-ecosystem Services, Graduate School of Agricultural and Life Sciences, The University of Tokyo, Tokyo 188-0002, Japan. E-mail: yamori@g.ecc.u-tokyo.ac.jp, ORCID: 0000-0001-7215-4736

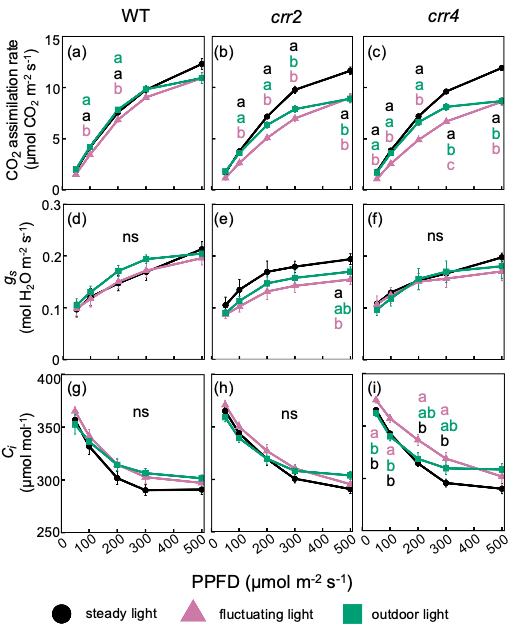

**Figure S1. Effects of the growth light regime on leaf gas exchange in each genotype.**

(a–c) CO₂ assimilation rate, (d–f) stomatal conductance (*gₛ*), and (g–i) intercellular CO₂ concentration (*Cᵢ*) in WT (a, d, g), *crr2* (b, e, h), and *crr4* (c, f, i) plants grown under steady light, fluctuating light, and outdoor light. The data in Figure 3 are replotted to compare growth light regimes within each genotype. Data represent means ± SE (*n* = 5). Different letters at each PPFD indicate significant differences among growth light regimes according to the Tukey–Kramer multiple comparison test (*P* < 0.05). Letters are shown only at PPFDs where significant differences were detected, and their colors correspond to the respective growth light regimes. ns indicates that no significant differences among growth light regimes were detected at any measurement PPFD.

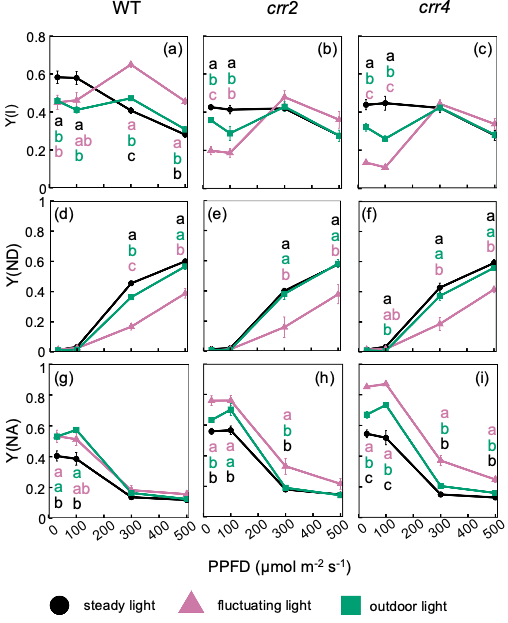

**Figure S2. Effects of the growth light regime on PSI photochemistry in each genotype.**

(a–c) Y(I), (d–f) Y(ND), and (g–i) Y(NA) in WT (a, d, g), *crr2* (b, e, h), and *crr4* (c, f, i) plants grown under steady light, fluctuating light, and outdoor light. The data in Figure 4 are replotted to compare growth light regimes within each genotype. Data represent means ± SE (*n* = 5). Different letters at each PPFD indicate significant differences among growth light regimes according to the Tukey–Kramer multiple comparison test (*P* < 0.05). Letters are shown only at PPFDs where significant differences were detected, and their colors correspond to the respective growth light regimes.

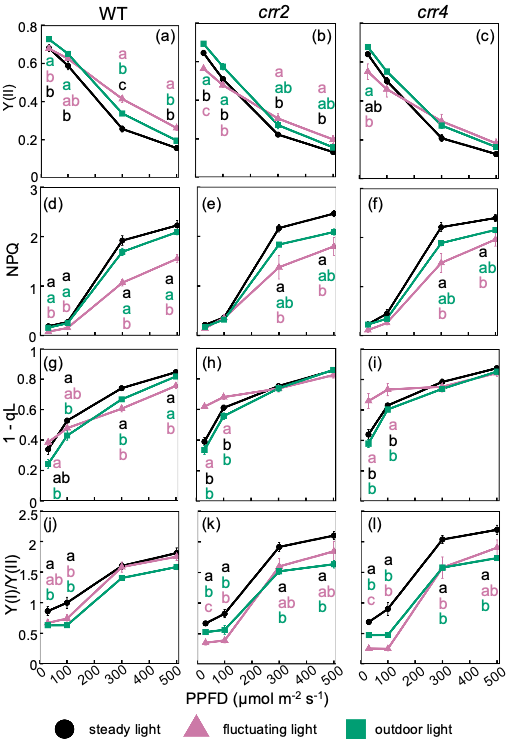

**Figure S3. Effects of the growth light regime on PSII photochemistry and the Y(I)/Y(II) ratio in each genotype.**

(a–c) Y(II), (d–f) NPQ, (g–i) 1 − qL, and (j–l) Y(I)/Y(II) in WT (a, d, g, j), *crr2* (b, e, h, k), and *crr4* (c, f, i, l) plants grown under steady light, fluctuating light, and outdoor light. The data in Figure 5 are replotted to compare growth light regimes within each genotype. Data represent means ± SE (*n* = 5). Different letters at each PPFD indicate significant differences among growth light regimes according to the Tukey–Kramer multiple comparison test (*P* < 0.05). Letters are shown only at PPFDs where significant differences were detected, and their colors correspond to the respective growth light regimes.

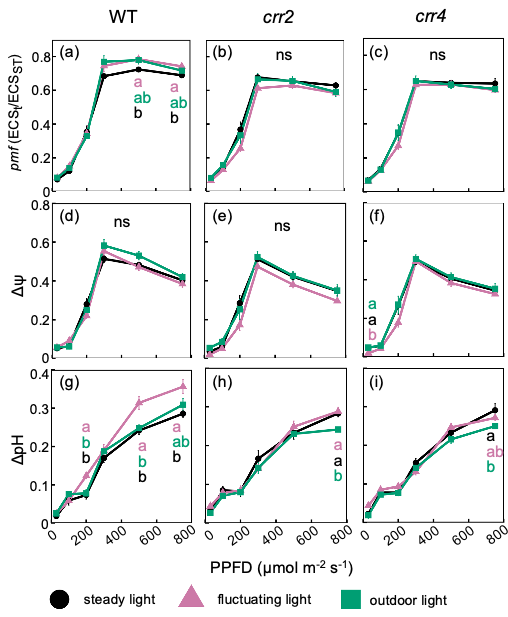

**Figure S4. Effects of the growth light regime on proton motive force and its components in each genotype.**

(a–c) Total *pmf*, (d–f) Δψ, and (g–i) ΔpH in WT (a, d, g), *crr2* (b, e, h), and *crr4* (c, f, i) plants grown under steady light, fluctuating light, and outdoor light. The data in Figure 6 are replotted to compare growth light regimes within each genotype. Data represent means ± SE (*n* = 6). Different letters at each PPFD indicate significant differences among growth light regimes according to the Tukey–Kramer multiple comparison test (*P* < 0.05). Letters are shown only at PPFDs where significant differences were detected, and their colors correspond to the respective growth light regimes. ns indicates that no significant differences among growth light regimes were detected at any measurement PPFD.

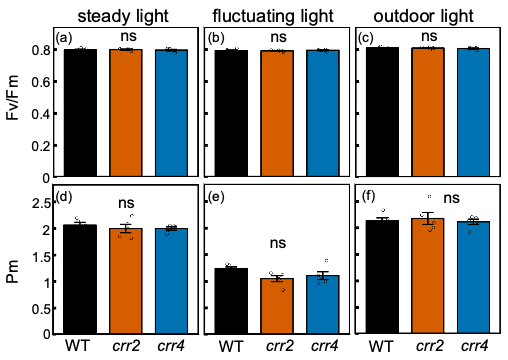

**Figure S5. Maximum quantum yield of PSII and maximum level of oxidizable P700 before the fluctuating-light treatment.**

(a–c) Maximum quantum yield of PSII (Fv/Fm) and (d–f) maximum level of oxidizable P700 (Pₘ) measured after 30 min of dark adaptation before the fluctuating-light treatment shown in Figures 7 and 8 in WT, *crr2*, and *crr4* plants grown under steady light (a, d), fluctuating light (b, e), and outdoor light (c, f). Bars represent means ± SE (*n* = 5), and individual data points are shown as circles. ns indicates no significant differences among genotypes within each growth light regime according to the Tukey–Kramer multiple comparison test (*P* < 0.05).
